# Carbon monoxide onboard public transport: lower exposures within Sheffield’s Clean Air Zone

**DOI:** 10.64898/2026.11.28.769685

**Authors:** Chelsey Leggat, Duncan Gardener, Mari Herigstad, Ines Ramos-Harrison

## Abstract

Commuters using public transport may be repeatedly exposed to traffic-related carbon monoxide (CO), yet onboard CO concentrations on UK buses are rarely monitored. This exploratory field study measured CO levels inside public buses in Sheffield, UK, comparing diesel and electric vehicles and examining environmental and operational factors that may influence onboard air quality. Two calibrated portable loggers recorded CO at 10-second intervals across six bus routes during peak (09:00 and 17:00) and off-peak (12:00 and 15:00) weekday periods over six weeks, with each route sampled in triplicate. Ventilation (number of windows open), passenger occupancy, traffic density, weather, clean air zone (CAZ) location and vehicle manufacture year were recorded for each journey. Diesel bus journeys were associated with higher onboard CO concentrations than electric bus journeys (P = 0.008), although vehicle age and sampling period differed between the two groups. Journeys outside the CAZ showed higher concentrations than those within it (P = 0.032), and older vehicles exhibited higher concentrations than newer vehicles (P = 0.017). Ventilation, traffic density, occupancy and weather showed observable but non-significant correlations with CO concentration. Because electric and diesel routes were sampled during different weeks, the vehicle-type comparison should be interpreted cautiously. Nevertheless, the findings suggest that both fleet characteristics and Clean Air Zone status may influence commuter exposure to CO.

## Introduction

Carbon monoxide (CO) is a colourless, odourless gas produced by the incomplete combustion of carbon-containing fuels and is a recognised component of urban air pollution. CO binds to haemoglobin (Hb) with an affinity far greater than oxygen, forming carboxyhaemoglobin (COHb) and reducing the blood’s oxygen-carrying capacity. At high concentrations, exposure can result in tissue hypoxia, organ damage, and death (Heinemann et al., 2014). Acute CO poisoning can also be difficult to recognise because symptoms, including headache, dizziness, nausea, and confusion, are non-specific and may resemble common illnesses (UK Health Security Agency, 2022; Chang et al., 2014).

While the effects of acute poisoning are well established, increasing attention is being paid to the potential health implications of long-term exposure to lower pollutant concentrations encountered in everyday environments. Air pollution has been associated with a wide range of adverse health outcomes, including neurological (Antaya et al., 2024; Jones et al., 2025; Chen et al., 2022), cardiovascular and cerebrovascular (Irfan et al., 2026; Chen et al., 2021; Cai et al., 2016), and respiratory diseases (Fonderson et al., 2024). Vulnerable groups, including older adults, pregnant individuals, and those with pre-existing cardiovascular or respiratory conditions, may be particularly susceptible to these effects (Raub et al., 2000). Although such outcomes cannot be attributed solely to CO, repeated exposure to air pollutants during routine daily activities may contribute to cumulative environmental exposure and long-term health risk.

Traffic-related air pollution is recognised as an important contributor to adverse cardiovascular and respiratory health outcomes (Boogaard et al., 2022). As road traffic remains a significant source of urban CO emissions, individuals who spend time in or near the transport network may experience repeated exposure. Public transport users are of particular interest because they often spend extended periods travelling within this environment. However, relatively little is known about onboard CO concentrations on buses, including in UK cities.

In South Yorkshire, bus travel is widely used, with reliance on bus services greatest among residents without access to a private car (South Yorkshire Mayoral Combined Authority, 2025). Consequently, the onboard bus environment may represent a recurring source of environmental exposure for a substantial proportion of the population. Previous research in Hong Kong reported measurable onboard CO concentrations across transport modes and suggested that vehicle characteristics, including size and configuration, may influence pollutant levels (Chan & Liu, 2001). However, differences in vehicle fleets, road infrastructure, regulatory frameworks, and background pollution levels limit the applicability of these findings to contemporary UK urban settings.

Alongside fleet electrification, Clean Air Zones (CAZs) have become an increasingly important policy intervention for improving urban air quality in the UK. These schemes aim to reduce vehicle emissions by discouraging the use of older and more polluting vehicles within designated urban areas. Although CAZs have been associated with improvements in ambient air quality and population health (Sarmiento et al., 2023; Chamberlain et al., 2026), less is known about whether such interventions translate into measurable reductions in pollutant exposure within public transport environments. Understanding whether passengers directly benefit from these policies is important for evaluating their broader public health impact.

Despite increasing investment in both fleet electrification and Clean Air Zones across UK cities, relatively little is known about how these interventions influence onboard CO exposure in public transport settings. Most previous studies have focused on ambient roadside pollution or have been conducted outside the UK, limiting their applicability to contemporary UK transport systems. Consequently, there remains a need to better understand the factors that influence passenger exposure to CO and the extent to which air-quality interventions translate into reductions in real-world exposure. This study therefore aimed to (i) quantify onboard CO concentrations across a range of Sheffield bus routes, (ii) compare diesel and electric bus journeys, and (iii) examine the influence of time of day, CAZ location, vehicle age, traffic density, weather conditions, and ventilation on onboard CO concentrations. We hypothesised that journeys undertaken on diesel buses and outside the CAZ would be associated with higher onboard CO concentrations than those on electric buses and within the CAZ owing to greater exposure to traffic-related emissions.

## Materials and methods

CO concentrations were measured using two portable data loggers (EasyLog EL-USB-CO300; Lascar Electronics, Salisbury, UK). Both instruments were configured to record CO concentrations continuously at 10-second intervals throughout the study period (March to April 2026). Prior to field deployment, the loggers were evaluated under controlled laboratory conditions. Known CO concentrations (15, 30, 65, and 100 ppm) were introduced into a sealed test chamber located within a fume hood, and logger readings were compared with the reference concentrations and with each other to assess accuracy and consistency. CO measurements were subsequently collected during bus journeys and during periods outside the public transport environment to provide contextual background observations.

### Public transport: Study area and route selection

Six bus routes within the city of Sheffield, UK, were selected to capture journeys both within and outside the Sheffield Clean Air Zone (CAZ) and to include both electric and diesel-powered services. Routes were distributed across the city, remained within Sheffield, and began in the city centre (Sheffield Interchange or Arundel Gate). Most were commuter routes serving residential areas or major destinations such as Meadowhall and Hillsborough. Route start and end points are listed in Table 1, and Figure 1 shows the routes in relation to the CAZ.

**Figure 1.**
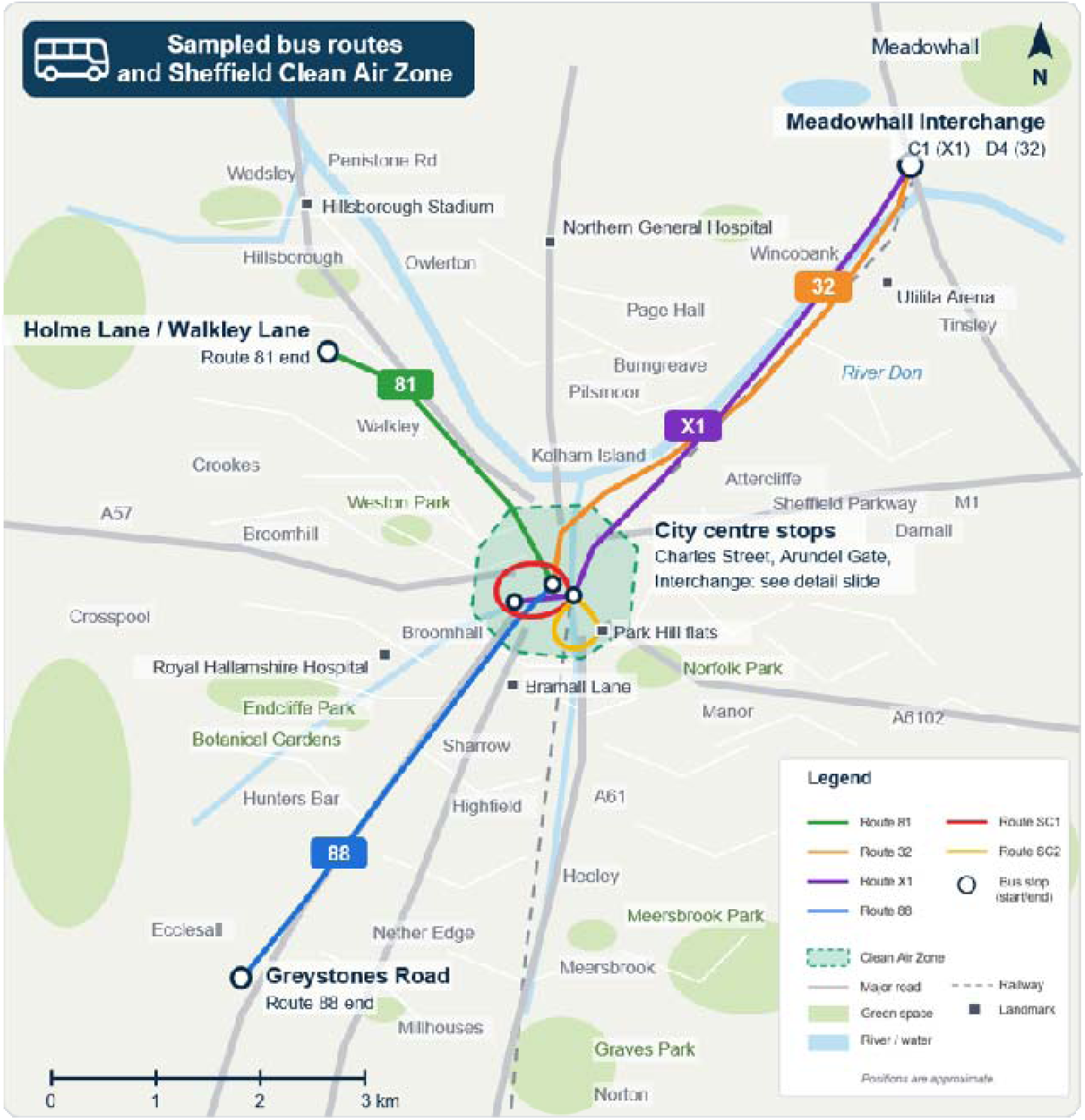
Schematic map representation of the sampled routes and the Sheffield Clean Air Zone (highlighted in green).

**Table 1.**
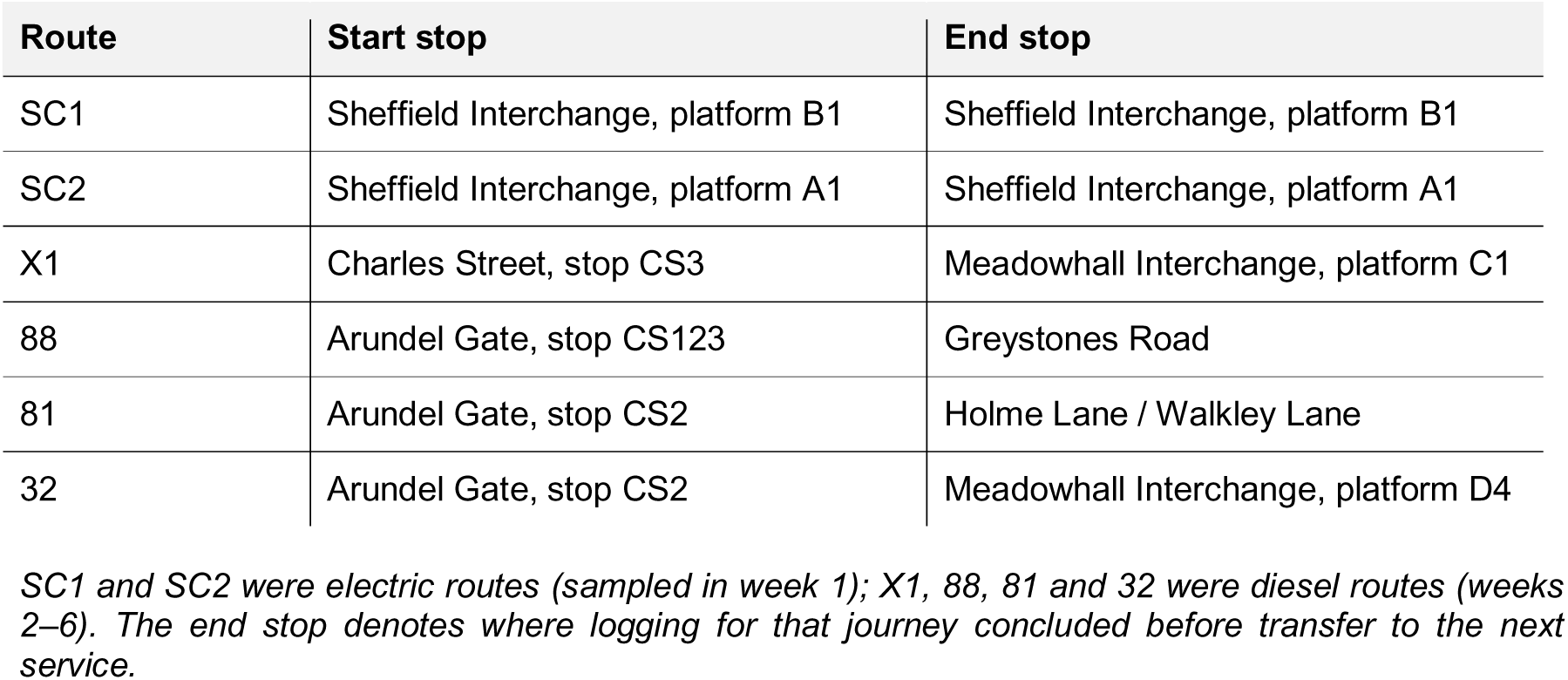
Bus routes sampled, with start and end stops.

Measurements on public transport were conducted on weekdays during peak (09:00 and 17:00) and off-peak (12:00 and 15:00) periods. Each route was sampled in triplicate to improve the reliability of route-level estimates. Most journeys lasted approximately one hour. For each journey, information was recorded on vehicle type (electric or diesel), time period (peak or off-peak), Clean Air Zone (CAZ) status (inside or outside the CAZ), traffic density (low, moderate, or high), weather conditions, passenger occupancy, vehicle registration, ventilation (number of windows open), and seating location. Passenger occupancy was defined as the maximum number of passengers present at any point during the journey, excluding the researcher. Traffic density was classified using a navigation application (Google Maps) at the start of each journey, while daily temperature and precipitation data were obtained from the national meteorological service (Apple Weather App). Seating locations were recorded according to the convention shown in Figure 2.

**Figure 2.**
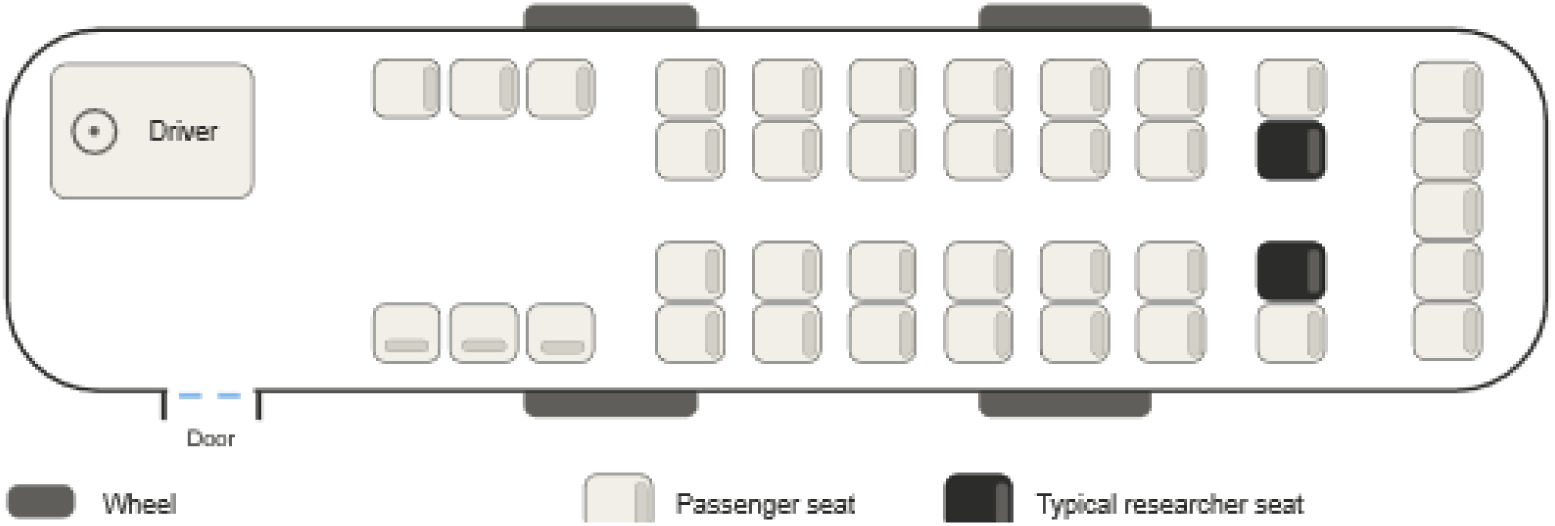
Bus seating plan showing a typical arrangement of where CO levels were monitored (filled seats; one row from the back, left or right aisle seats). Seating arrangements were usually within the same spot unless the seat was already taken, in which case the closest seat available would be the location of CO monitoring. Image edited with AI.

### Ambient data

To provide a comparison with onboard concentrations, additional CO measurements were collected outside bus vehicles at roadside locations and bus stops for 5 minutes prior to bus departure and 5 minutes after bus arrival. These roadside measurements were also compared with ambient CO data obtained from six Department for Environment, Food and Rural Affairs (DEFRA) Automatic Rural and Urban Network (AURN, https://uk-air.defra.gov.uk/interactive-map) stations that measure CO on the specific days and times of our data collection: London Kensington, London Marylebone, Edinburgh, Leeds, Belfast, and Cardiff. There are no AURN stations in Sheffield that measure CO.

### Data analysis

All data was organised using Microsoft Excel (Microsoft Corporation, Redmond, USA) and analysed using SPSS (SPSS IBM, Chicago, USA). All data was tested for normality prior to analysis (Shapiro-Wilk) and the appropriate parametric or non-parametric analysis approach taken. Descriptive summary statistics including means and peak (max) CO levels were calculated for each journey and used in the subsequent analysis. The following analyses were undertaken:

1. Correlation analysis to determine accuracy of the loggers (between loggers and against target concentrations).
2. Comparisons between CO levels on electric buses vs diesel buses, peak vs off peak routes, within or outside the CAZ and within buses or outside (adjacent to bus stops).
3. Correlations were calculated for CO levels vs other explanatory variables: vehicle age, traffic density, ventilation level, passenger occupancy and weather conditions (temperature, precipitation).

## Results

### Validation of CO monitoring equipment

The two loggers agreed closely with the target concentrations (Logger 1 vs target concentration: r=0.98, p<0.0001; Logger 2 vs target concentration: r=0.98, p<0.001) and with each other (r=0.99, p<0.0001). Figure 3 shows the stepwise increments and target concentrations for both loggers.

**Figure 3.**
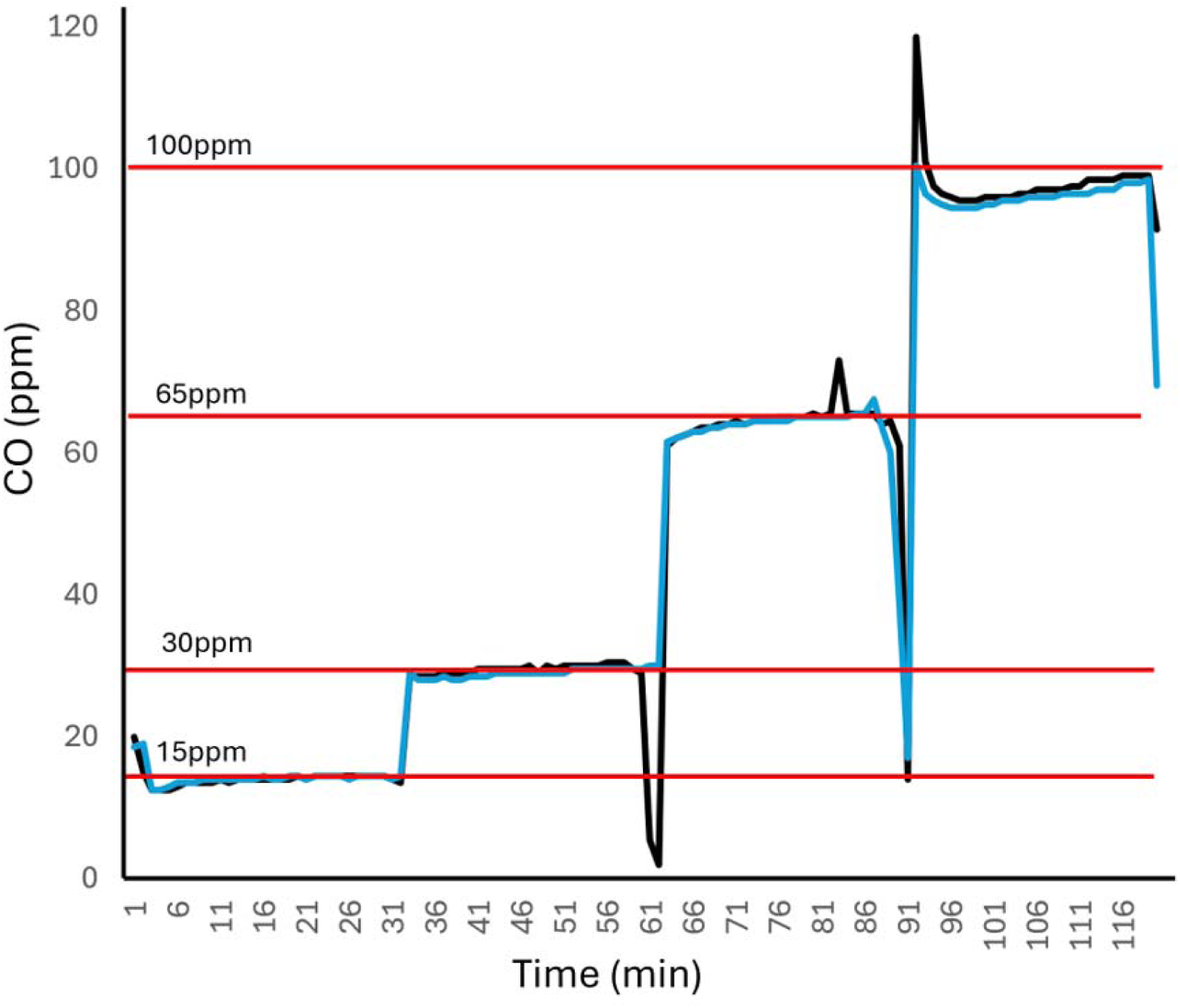
CO measurements of L1 (black line) and L2 (blue line) during continuous stepwise exposure within the laboratory setting. Target values are indicated by the red lines.

### Roadside CO Concentrations and Contextual Comparison

Average CO levels collected adjacent to bus stops (roadside measurements) were on par with average roadside measurements from comparable UK cities (Figure 4).

**Figure 4.**
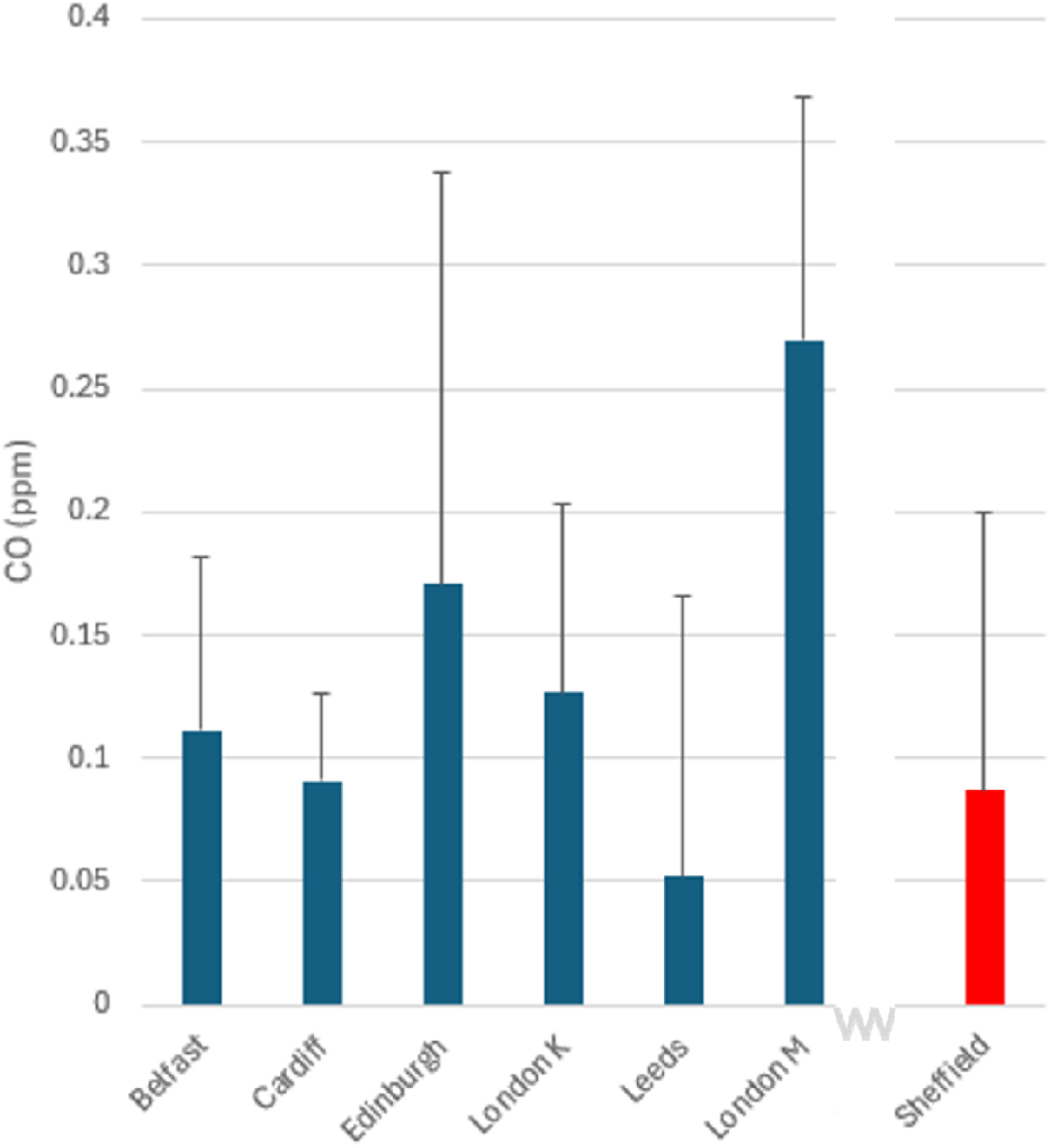
CO measurements (ppm) across AURN stations in Belfast, Cardiff, Edinburgh, London K (Kensington), Leeds, and London M (Marylebone), all presented in blue, and roadside measurements taken in Sheffield, in red. Error bars are standard deviations.

### On-Bus CO levels versus roadside measurements

CO levels were measured significantly higher on buses (median = 0.328ppm, IQR 0.089ppm - 0.773ppm) compared to roadside measurements (median = 0.056ppm, IQR 0.013ppm - 0.122ppm, U = 43.0, p < 0.001; Figure 5A). This relationship remained significant when looking at electric vehicles and diesel vehicles separately: CO levels were significantly higher onboard electric buses (median = 0.075ppm, IQR 0.045ppm - 0.0.195ppm) versus roadside (median = 0.010ppm, IQR 0.004ppm - 0.016ppm, U = 0.0, p = 0.008), and significantly higher onboard diesel buses (median = 0.713ppm, IQR 0.378ppm - 0.908ppm) versus roadside (median = 0.056ppm, IQR 0.011ppm - 0.157ppm, U = 14.0, p < 0.001).

**Figure 5.**
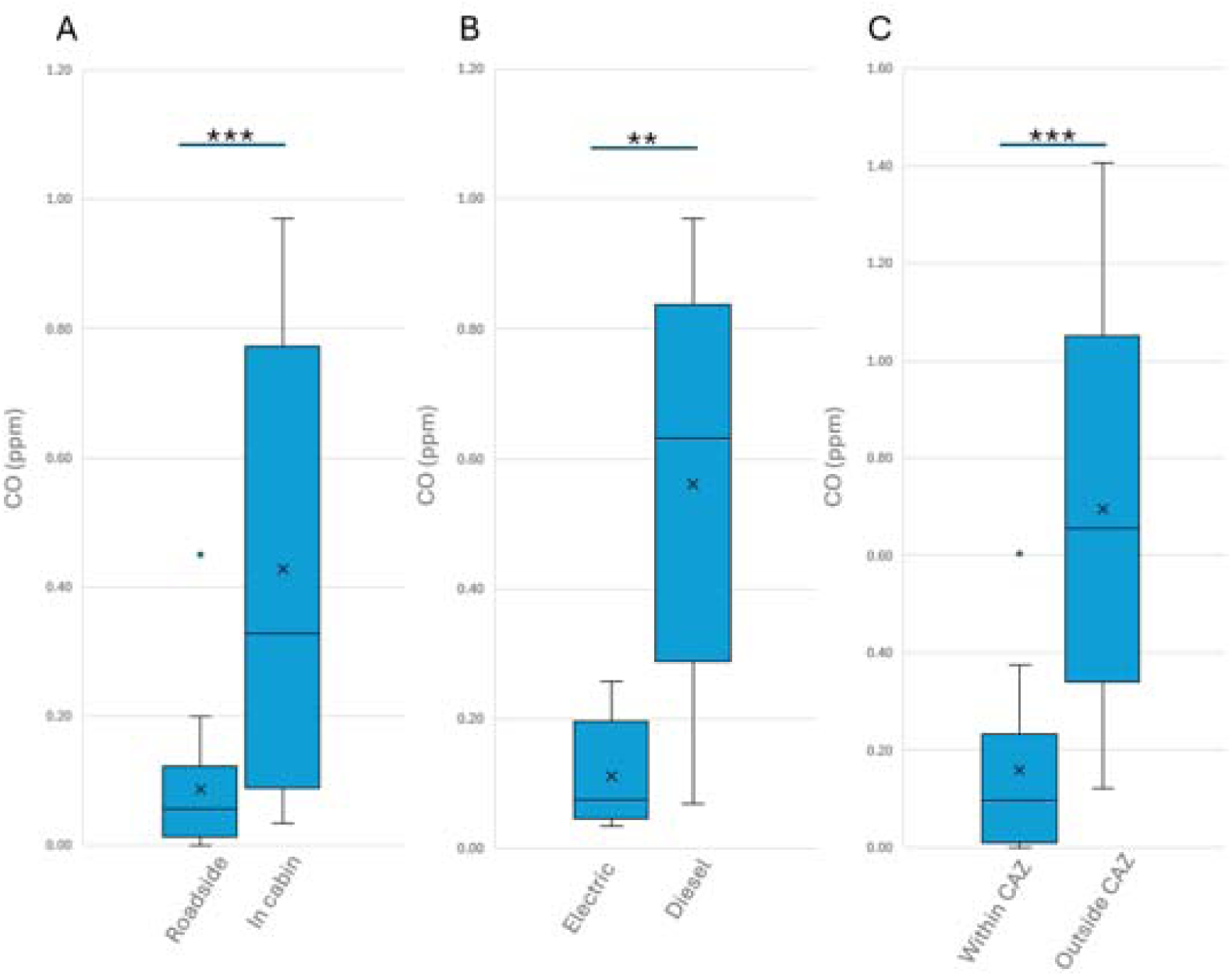
A. Roadside vs onboard CO levels. B. CO levels in electric vs diesel vehicles. C. CO levels within and outside the CAZ. ** p<0.01, *** p<0.001.

### Onboard CO levels by vehicle type

There was a measurable difference in CO concentration levels between electric and diesel buses, with the higher CO doses being recorded onboard diesel buses. A Mann–Whitney U test indicated that electric (median = 0.075ppm, IQR 0.045ppm - 0.195ppm) differed significantly from diesel vehicles (median = 0.631ppm, IQR 0.288ppm - 0.838ppm, U = 5.0, p = 0.006; Figure 5B). Peak CO concentrations differed markedly between vehicle types, reaching 34.5 ppm on electric buses and 318.5 ppm on diesel buses. These maxima were recorded during the morning (09:00) and evening (17:00) peak periods, respectively. As journey-average concentrations remained substantially lower, these measurements likely reflected transient exposure events rather than sustained exposure throughout the journey.

### CO concentration at peak vs off-peak time

No statistically significant differences in CO concentrations were observed between peak and off-peak sampling periods. On-board CO concentrations were not significantly different during off-peak journeys (median = 0.342 ppm, IQR: 0.077-0.738 ppm) compared to during peak journeys (median = 0.241 ppm, IQR: 0.102-0.612 ppm, Mann-Whitney U = 126.0, p = 0.736). Roadside concentrations showed a similar pattern, with no significant difference between peak (median = 0.013 ppm, IQR: 0.004-0.091 ppm) and off-peak periods (median = 0.043 ppm, IQR: 0.015-0.133 ppm; U = 91.5, p= 0.110).

### CO Concentrations Within and Outside the Clean Air Zone

A difference in CO concentrations was observed between locations inside and outside the CAZ. To minimise confounding by vehicle characteristics, this analysis was restricted to diesel buses and compared measurements obtained from the same vehicles as they travelled between the two zones. Paired analysis demonstrated that onboard CO concentrations were significantly higher outside the CAZ (median = 0.657 ppm, IQR 0.340-1.051 ppm) than within the CAZ (median = 0.097 ppm, IQR 0.010-0.234 ppm; U = 16.0, p = 0.001; Figure 5C).

Similarly, there was a significantly higher level of roadside CO outside the CAZ (median = 0.153ppm, IQR 0.035ppm - 0.386ppm) versus within the CAZ (median = 0.023ppm, IQR 0.004ppm - 0.061ppm, U = 35.0, p = 0.033).

Diesel buses operating outside the CAZ recorded significantly higher onboard CO concentrations than those observed at adjacent roadside locations, suggesting an accumulation of CO within the bus environment under non-CAZ operating conditions (bus median = 0.657 ppm, IQR: 0.340-1.051 ppm; roadside median = 0.153 ppm, IQR: 0.035-0.386 ppm; U = 26.0, p = 0.007). However, within the CAZ, onboard and roadside CO concentrations were not significantly different (bus median = 0.097 ppm, IQR: 0.010-0.234 ppm; roadside median = 0.023 ppm, IQR: 0.004-0.061 ppm; U = 54.0, p = 0.319; Bonferroni-adjusted α = 0.025). In addition, no significant difference in onboard CO concentrations was observed between electric and diesel buses operating within the CAZ (electric median = 0.075 ppm, IQR: 0.045-0.195 ppm; diesel median = 0.097 ppm, IQR: 0.010-0.234 ppm; Mann-Whitney U = 30.0, p = 1.000).

### Other explanatory variables

Vehicle age data were available for 47% of sampled buses based on registration plate information obtained from the Driver and Vehicle Licensing Agency (DVLA). The mean vehicle age was 10.1 ± 6.2 years. All electric buses were 2 years old, while diesel buses had a mean age of 12.5 ± 4.8 years. Given this difference, only diesel buses were included in subsequent correlation analyses relating specifically to age. Mean passenger occupancy was 11.4 ± 5.4 passengers per journey. Of the vehicles sampled, 18 were single-deck buses and 14 were double-deck buses. Mean passenger occupancy during peak periods was 11.7 ± 6.3 passengers, compared with 11.1 ± 4.4 passengers during off-peak periods.

Traffic conditions were assessed using Google Maps and categorised as low (n = 14), low-to-moderate (n = 10), moderate (n = 8), moderate-to-high (n = 4), and high (n = 0). Weather conditions were assessed using data from the Met Office accessed through the Apple Weather application. Mean precipitation during sampling was 0.99 ± 1.8 mm. No precipitation was recorded on 16 sampling days, while precipitation occurred on 20 sampling days, with a mean rainfall of 1.78 ± 2.1 mm. Mean ambient temperature during sampling was 11.4 ± 5.4°C. Traffic and weather classifications were assigned at the sampling-day level; where multiple journeys were undertaken on a given day, all journeys were analysed using the conditions recorded for that day.

Ventilation conditions were assessed by recording the number of open windows on each journey. The mean number of open windows was 1.1 ± 1.1. No windows were open during 14 journeys, one window was open during 11 journeys, two windows were open during six journeys, three windows were open during four journeys, and five windows were open during one journey.

Figure 6 summarises the relationships between onboard CO concentrations and the explanatory variables examined, including vehicle age, passenger occupancy, vehicle type (single- versus double-deck), traffic conditions, precipitation, ambient temperature, and ventilation status.

**Figure 6.**
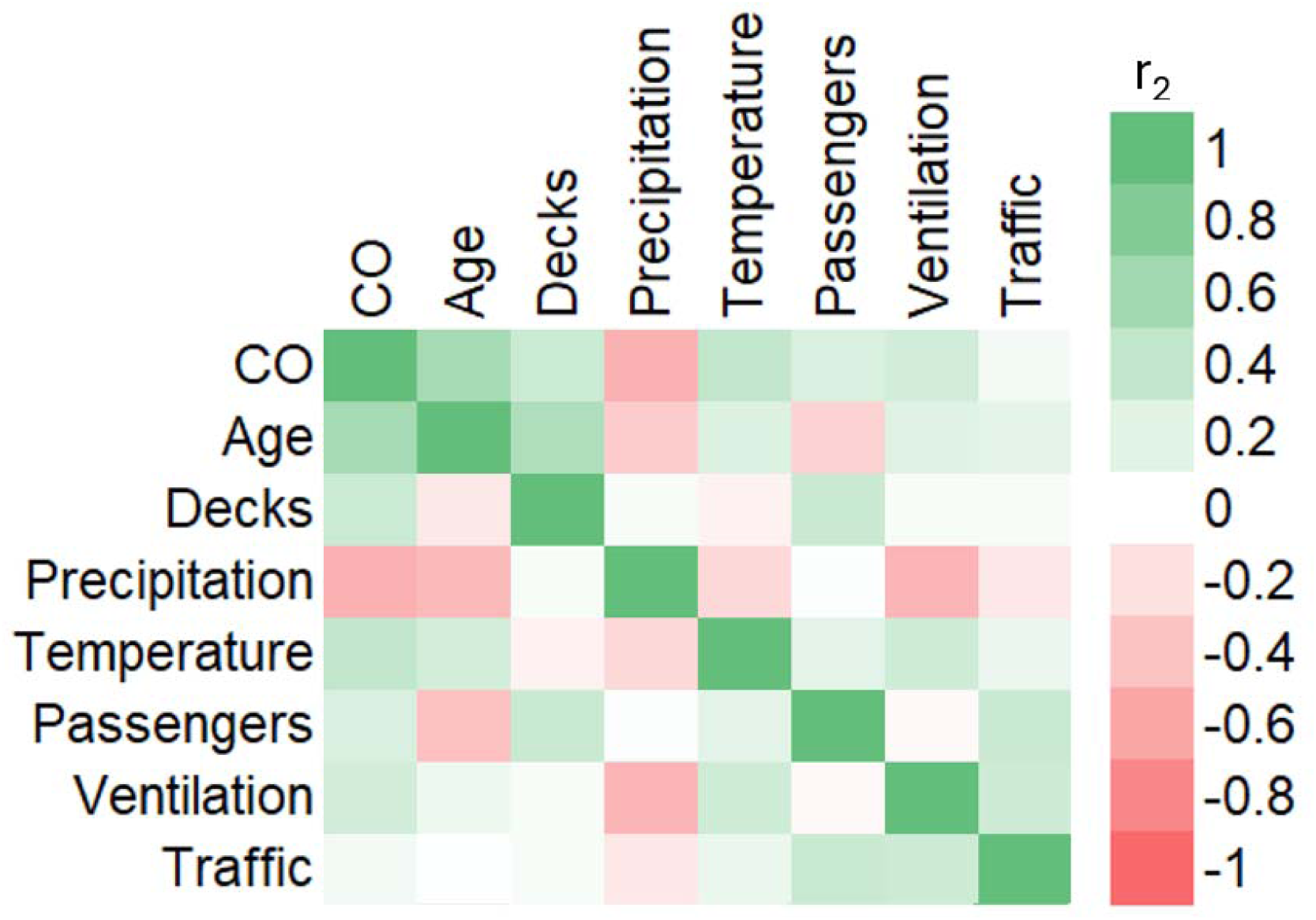
Correlation matrix, showing correlations between all explanatory variables (Spearman’s rho).

Correlation analysis identified several significant associations (Figure 6). On board CO concentrations were positively correlated with vehicle age (p = 0.017) and ambient temperature (p = 0.018) and negatively correlated with precipitation (p = 0.001). In addition, precipitation was negatively correlated with ventilation, measured as the number of open windows (p = 0.003), while passenger occupancy was positively correlated with traffic level (p = 0.042).

## Discussion

This study demonstrates that onboard exposure to carbon monoxide (CO) on public buses is influenced by both vehicle characteristics and the wider urban environment.

Onboard CO concentrations were higher on diesel bus journeys than on electric bus journeys and were consistently higher than corresponding roadside concentrations. Furthermore, both onboard and roadside concentrations were significantly lower within Sheffield’s Clean Air Zone (CAZ) than outside it. No differences were observed between peak and off-peak travel periods, suggesting that factors such as vehicle age, vehicle type, route environment and meteorological conditions may exert a greater influence on onboard CO concentrations than time of day alone. Together, these findings indicate that passenger exposure to CO is shaped by a combination of transport technology, fleet characteristics and urban air-quality interventions.

Higher onboard CO concentrations observed on diesel buses are consistent with the chemistry of internal combustion, whereby incomplete oxidation of carbon-containing fuels generates CO, particularly under the repeated acceleration and deceleration characteristic of urban driving conditions (Jang et al., 2021). Electric buses produce no direct exhaust emissions, and CO measured onboard such vehicles is therefore likely to originate largely from the surrounding ambient environment. The direction of these findings is consistent with previous evidence that transport electrification can reduce passenger exposure to gaseous traffic-related pollutants (Tsoi et al., 2023). The lower concentrations observed on electric buses therefore support wider arguments for transport electrification as a strategy for improving urban air quality while contributing to net-zero objectives (Abdelkareem et al., 2025). However, because the electric buses sampled in this study were substantially newer than the diesel buses, and because the two vehicle types were sampled during different weeks, the independent contributions of propulsion technology and vehicle age cannot be fully separated.

A particularly robust finding was the reduction in CO concentrations observed within the Sheffield CAZ. Concentrations were significantly lower both onboard buses and at roadside locations within the zone, consistent with the intended objective of low-emission-zone policies to reduce urban pollution from road traffic (Sarmiento et al., 2023). Importantly, this effect was observed not only between routes but also when comparing measurements collected from the same diesel vehicles as they operated inside and outside the CAZ, reducing the likelihood that the findings were driven solely by vehicle-specific factors. Furthermore, while onboard CO concentrations exceeded adjacent roadside concentrations outside the CAZ, no significant difference was observed between onboard and roadside concentrations within the zone. This suggests that CAZ implementation may not only reduce ambient pollutant concentrations but may also reduce pollutant accumulation within the onboard environment. Although CO was not eliminated entirely, the reductions observed are consistent with evidence from other low-emission-zone schemes demonstrating air-quality and public-health benefits (Chamberlain et al., 2026).

Vehicle age was also identified as an important determinant of exposure. Older vehicles exhibited significantly higher onboard CO concentrations than newer vehicles, consistent with improvements in combustion efficiency, emission-control technologies and fuel-management systems over time, as well as the disproportionate contribution of ageing vehicles to urban emissions (Singam et al., 2024). Vehicle age may additionally act as a proxy for cumulative engine wear and degradation of emission-control systems, both of which may increase CO production. This finding has practical implications for bus fleet renewal programmes, suggesting that replacement of older diesel vehicles may reduce passenger exposure even before full fleet electrification is achieved.

Ambient temperature was positively associated with CO concentrations, whereas precipitation was negatively associated with CO, likely reflecting meteorological effects on pollutant dispersion and wet deposition (Jacob & Winner, 2009; Swinnerton et al., 1971). Ventilation, traffic density and passenger occupancy showed weaker, non-significant relationships with onboard CO concentrations. The positive, although non-significant, association between open windows and CO concentrations may reflect the ingress of externally derived pollutants. It may also be influenced by passenger behaviour, as windows are more likely to be opened during warmer weather (Delfino et al., 2012; Abi-Esber & El-Fadel, 2012), although it is possible that the relationship is in part driven by the significant link between temperature and CO concentrations. The weak association observed with traffic density contrasts with studies reporting elevated CO concentrations under heavier traffic conditions (Zhang & Batterman, 2013), potentially reflecting the limited range of traffic conditions sampled, the limited granularity of this measure, and the stronger influence of vehicle characteristics and passenger-environment air exchange (Knibbs et al., 2011). Passenger occupancy was not significantly associated with onboard CO concentrations, suggesting that traffic-derived emissions exert a greater influence on exposure than passenger numbers themselves (Yang et al., 2015).

Although average onboard CO concentrations were generally low, several journeys exhibited brief but substantial concentration spikes, with peak values reaching 318.5 ppm on diesel buses. These events were transient and therefore not reflected in journey-average concentrations; however, they may indicate short-duration encounters with concentrated exhaust plumes, local traffic conditions, or other highly localised emission sources. Such findings suggest that reliance solely on average concentrations may underestimate the variability of passenger exposure and highlight the need for future studies to investigate the frequency, causes, and physiological relevance of short-term high-concentration exposure events.

The present findings are relevant to public health because of the well-established toxicology of CO. Following inhalation, CO binds to haemoglobin with high affinity, forming carboxyhaemoglobin (COHb) and reducing the oxygen-carrying capacity of the blood (Westphal et al., 2002). Interpretation of the concentrations observed in the present study requires appropriate context. The World Health Organization (WHO) air quality guidelines recommend a 24-hour average CO concentration of 4 mg/m³ (approximately 3.5 ppm) as a health-based guideline value. Average onboard concentrations recorded in this study were generally below this threshold, suggesting that typical passenger exposures were relatively low. However, repeated low-level exposure has been associated with symptoms including headache, fatigue, nausea and impaired cognitive performance (Rose et al., 2016), and transient concentration spikes were also observed during a small number of journeys. Consequently, differences in onboard exposure associated with vehicle type, fleet age and operating environment may still be relevant for individuals who spend substantial amounts of time using public transport.

Particular consideration may be warranted for vulnerable populations. Experimental studies have demonstrated that prolonged exposure to CO concentrations below 4 ppm can alter cardiac development in embryonic models (Matias et al., 2024), while epidemiological studies have linked ambient CO exposure with adverse foetal outcomes (Dadvand et al., 2011; Ritz et al., 2002), preterm birth (Ming et al., 2024), and neurodevelopmental effects (Levy, 2015). Notably, peak CO concentrations recorded on a subset of diesel bus journeys in the present study were comparable to, or exceeded, concentrations reported in the homes of pregnant women in the UK (Place et al., 2025). Although the health implications of such transient exposures remain unclear, these findings suggest that public transport may represent a previously under-recognised source of CO exposure for some vulnerable individuals.

Previous research has linked elevated ambient CO concentrations with adverse neurological, cerebrovascular, and cardiovascular outcomes. In Sheffield, periods of elevated CO have been associated with increased morbidity and mortality from stroke (Maheswaran et al., 2005), while experimental studies have demonstrated measurable neurological and cerebrovascular effects following low-dose CO exposure in healthy adults (Bendell et al., 2020). These findings suggest that even relatively modest increases in CO exposure may have physiological consequences and reinforce the importance of understanding exposures occurring within everyday transport environments.

More broadly, there is growing interest in the role of environmental pollutants in neurological and neurodegenerative disease. Multiple sclerosis (MS), a chronic inflammatory disorder characterised by demyelination and axonal injury, is thought to arise through a complex interaction of genetic and environmental factors. Recent modelling studies have suggested that air pollution may contribute to disease progression, with CO identified as a pollutant of particular interest (Vazifehdan et al., 2024). Although the mechanisms remain incompletely understood and are unlikely to be attributable to CO alone, experimental evidence suggests that CO exposure may influence myelin integrity and neural development, providing biological plausibility for further investigation. Interestingly, delayed neurological sequelae following CO poisoning are frequently characterised by white matter injury and demyelination, sharing some pathological features with demyelinating disorders such as MS (Thom et al. 2004). While these conditions differ substantially in their underlying pathophysiology and occur across markedly different exposure scenarios, both involve disruption of myelin structure and function, highlighting the potential vulnerability of myelin to environmental insults. Taken together, these observations underscore the importance of understanding the potential long-term neurological consequences of repeated exposure to traffic-related pollutants, particularly among individuals who experience frequent or prolonged exposure within urban transport environments.

While passenger exposure is generally intermittent, occupational exposure among bus drivers may be considerably greater owing to prolonged daily occupancy of the transport environment. Drivers may therefore accumulate substantially higher cumulative exposures over time than typical commuters. Future studies incorporating personal exposure monitoring of transport workers would help determine whether occupational exposure differs according to vehicle type, route characteristics, and urban air-quality interventions.

The health implications of these findings should nevertheless be considered alongside the substantial benefits associated with public transport use. Public transport has been linked to increased physical activity, improved cardiovascular health, reduced adiposity, and positive effects on mental wellbeing (Patterson et al., 2024). The present findings should therefore not be interpreted as detracting from the clear societal and health benefits of public transport. Instead, they highlight opportunities to further enhance those benefits through continued fleet modernisation, electrification, and urban air-quality interventions that reduce exposure to transport-related pollutants.

### Study Limitations

As with all field-based environmental exposure studies, several limitations should be acknowledged. First, the study was conducted within a single city and involved a limited number of bus routes, which may constrain the generalisability of the findings to other transport networks, vehicle fleets, or urban environments. Although studies conducted elsewhere have reported broadly similar patterns of pollutant exposure on public transport, the effects of interventions such as CAZs are likely to vary according to local fleet composition, geography, traffic conditions, and regulatory implementation.

Second, electric and diesel routes were sampled sequentially rather than concurrently. Consequently, comparisons between vehicle types may have been influenced by temporal variation in weather conditions, traffic patterns and background air pollution occurring during the study period. Although each route was sampled in triplicate and explanatory variables were incorporated into the analysis, residual confounding cannot be excluded. Furthermore, the electric buses sampled were substantially newer than the diesel buses (2 years versus 12.5 ± 4.8 years on average), making it difficult to fully disentangle the independent effects of propulsion technology and vehicle age. Future studies should seek to compare vehicles of similar age or use concurrent sampling designs to better isolate these effects.

Third, vehicle age data were only available for 47% of sampled vehicles. Although sufficient data were available to detect a significant association between vehicle age and CO concentrations, a more complete dataset would enable greater confidence in estimating the contribution of vehicle age to passenger exposure.

Despite these limitations, the study provides a detailed assessment of onboard and roadside CO concentrations across diesel and electric bus routes within the context of a UK Clean Air Zone. The findings identify vehicle type, vehicle age, weather conditions, and CAZ status as important determinants of exposure and provide evidence that both fleet electrification and low-emission transport policies may contribute to reducing passenger exposure to CO. Future studies incorporating larger route networks, multiple cities, longitudinal sampling, and additional pollutants would further strengthen understanding of how public transport systems influence commuter air pollution exposure.

## Conclusion

This exploratory study demonstrates that onboard CO concentrations on public buses vary according to both vehicle characteristics and operating environment. Higher concentrations were associated with diesel bus journeys, operation outside the Sheffield CAZ, and older vehicles. The most robust finding was the consistent reduction in both onboard and roadside CO concentrations within the CAZ, supporting the potential value of low-emission transport policies in reducing commuter exposure. Together, these findings suggest that fleet modernisation, electrification and Clean Air Zones may each contribute to reducing onboard CO exposure and improving the environmental quality of public transport systems.

Importantly, the reduction in both onboard and roadside CO concentrations observed within the CAZ suggests that such interventions may provide direct benefits to public transport users in addition to improving ambient air quality.

## Notes

### Competing Interest Statement

The authors have declared no competing interest.

